# DuoSparse: Dual-agent-guided Sparse Multi-objective Optimization for Microbial Cell Factory Design

**DOI:** 10.64898/2026.12.09.772503

**Authors:** Wenbin Liao, Le Wang, Xuefeng Yan

**Affiliations:** Key Laboratory of Smart Manufacturing in Energy Chemical Process, Ministry of Education, East China University of Science and Technology, Shanghai 200237, P. R. China; No. 130, Meilong Road, Shanghai, China

**Keywords:** Large language model agents, Sparse multi-objective optimization, Strain design, Enzyme-constrained metabolic models, Citric acid, Bioleaching

## Abstract

Microbial cell factories produce specialty chemicals and can supply organic acids for metal recovery from industrial residues. Selecting sparse edit combinations that balance product secretion, growth and substrate use is challenging because of the large combinatorial search space and context-dependent intervention effects. Here, we present DuoSparse, a large-scale sparse multi-objective evolutionary algorithm guided by biological priors for strain design. We configured two agents based on a large language model: the Analyst combines tool-assisted retrieval from literature, databases and the host model with task-specific reasoning, while the Reviewer checks source-linked claims and assigns gene importance and confidence ratings. Frozen before optimization, these priors direct search effort towards higher-priority genes while keeping all model-supported editable genes eligible. An adapted evaluation module maps complete edit combinations to enzyme-use constraints and predicts phenotypes using enzyme-constrained genome-scale metabolic models. For 2-phenylethanol production from glucose in *Saccharomyces cerevisiae*, DuoSparse improved convergence and coverage of predicted metabolic trade-offs relative to the nondominated sorting genetic algorithm II (NSGA-II) and numerically prescored sparse methods, with 69.4% fewer edited genes on average than NSGA-II. Shuffling gene priorities reduced trade-off coverage and increased mean edit count. For citrate production from glycerol in *Yarrowia lipolytica*, DuoSparse more consistently identified designs combining high predicted secretion with few edits than numerically prescored sparse methods. Overall, DuoSparse advances evidence-guided sparse strain design across production tasks and provides a computational foundation for developing glycerol-derived bioleachants for rare-earth recovery and circular resource use.

## 1. Introduction

Microbial cell factories can convert carbon substrates into valuable chemicals, but achievable production depends on the host, target compound and cultivation conditions (Kim et al., 2025). For example, coordinated engineering of central carbon and aromatic amino acid metabolism increased 2-phenylethanol production in *Saccharomyces cerevisiae* (Hassing et al., 2019). Applications also extend to biomining: engineering acid-producing bacteria has improved rare-earth extraction (Schmitz et al., 2025), and *Yarrowia lipolytica* broth produced from biodiesel-derived glycerol (Makri et al., 2010) has been used to leach lanthanides from spent catalysts (Azevedo et al., 2019). These applications motivate selecting small sets of genetic interventions that balance product secretion, growth and substrate demand. However, identifying such combinations becomes difficult as the number of editable genes increases and intervention effects depend on metabolic context. Genome-scale metabolic models provide a mechanistic basis for predicting how interventions redistribute cellular fluxes (Volk et al., 2023). Enzyme-constrained genome-scale metabolic models (ecGEMs) further connect metabolic fluxes to enzyme capacities and can incorporate quantitative proteomics (Sanchez et al., 2017). GECKO 3.0 provides workflows for reconstructing and analysing these models using kinetic and proteomic data, including predicted kinetic parameters when experimental information is limited (Chen et al., 2024). These developments support evaluation of production strategies under cellular resource constraints (Lu et al., 2024).

Computational strain design has progressed through complementary approaches: OptKnock identifies growth-coupled deletions, OptGene searches knockout combinations, and OptForce infers coordinated flux changes required for overproduction (Burgard et al., 2003; Patil et al., 2005; Ranganathan et al., 2010). More recently, ecFactory used enzyme allocation and network connectivity to identify intervention combinations for yeast chemical production (Domenzain et al., 2025). StrainOptimizer uses multiscale metabolic models incorporating expression and proteome constraints to identify engineering targets, with experimental validation in sclareol-producing yeast (Wang et al., 2026). MetaStrain combined product-specific candidate screening with metaheuristic searches for knockouts, knockdowns and overexpression, evaluating combinations with ecGEMs (Liao et al., 2026). Restricting candidate genes makes search more tractable but may exclude useful combinations, as intervention effects depend on genetic context (Segre et al., 2005). Retaining all model-supported editable genes preserves opportunities to discover such combinations but enlarges the combinatorial search space. This motivates large-scale sparse multi-objective optimization to explore metabolic trade-offs while favouring small edit sets that limit experimental cost and implementation complexity.

Large-scale multi-objective optimization addresses the computational challenge of searching many variables under competing objectives. Relevant advances include grouping-based problem transformation (Zille et al., 2017) and learning sparse search subspaces with neural networks (Tian et al., 2021). SparseEA explicitly separates variable activation from continuous values and uses variable scores to guide sparse search (Tian et al., 2019); SparseEA2 further coordinates mask mutation with grouped variation of continuous variables (Zhang et al., 2023). These mechanisms suit strain design, where relatively few genes should be edited within a large candidate set. For the numerically prescored SparseEA considered here, the prescoring step consumes phenotype evaluations on individual gene perturbations without directly assessing their effects within edit combinations. Biological evidence offers an alternative basis for gene prioritization, reserving these evaluations for combination search.

Large language models (LLMs) offer a means to organize such evidence, supported by advances in learning from textual examples and following instructions (Brown et al., 2020; Ouyang et al., 2022). LLM-based agents combine these language capabilities with task-directed workflows that can select actions, invoke external software tools and use returned information to guide subsequent decisions. Tools can retrieve publications, query biological databases or inspect metabolic models. ReAct established a framework for interleaving reasoning, actions and external observations (Yao et al., 2022). Scientific applications include ChemCrow for chemistry tool use (A et al., 2024), BioDiscoveryAgent for proposing genetic perturbations using literature and experimental feedback (Roohani et al., 2025), and D2Cell for linking literature-derived engineering strategies to hybrid deep learning and metabolic modelling (Li et al., 2026). Yet translating retrieved evidence into gene priorities requires checking its relevance to the host, product and intervention context. Verification approaches motivate separating evidence interpretation from review (Dhuliawala et al., 2024), particularly when distinguishing effects attributable to individual edits from outcomes observed only for combinations.

Here, we present DuoSparse, which integrates dual-agent construction of biological priors, sparse multi-objective evolutionary search and ecGEM-based phenotype evaluation. An Analyst agent retrieves and interprets gene-specific evidence from the literature, databases and host model; a Reviewer agent checks source-linked claims and assigns importance and confidence ratings. Frozen before optimization, these priorities guide initialization and variation within SparseEA2 while keeping all model-supported editable genes eligible. The search determines edit combinations, directions and strengths, and an adapted ecGEM evaluation workflow predicts their joint phenotypic effects. We assess the contributions of evidence review, gene-specific priorities and the search backbone using glucose-to-2-phenylethanol production in *S. cerevisiae*. We then rebuild the prior for glycerol-to-citrate production in *Y. lipolytica* to examine cross-task applicability and identify candidates for bioleachant development.

## 2. Materials and methods

### 2.1. Problem formulation for multi-objective strain design

The search included all *D* genes with editable enzyme-use bounds coupled to metabolic reactions, without product-specific prescreening. A design **x** in the intervention space X specified a knockout (KO), knockdown (KD) or overexpression (OE) for each selected gene, with a strength parameter for the latter two interventions. Unedited genes retained their original enzyme-use bounds.

ecGEMs link reaction capacities to enzyme availability and catalytic turnover (Sanchez et al., 2017). Let **v** denote the vector of metabolic fluxes, enzyme-use variables and the protein-pool variable, and **S**_ec_ the augmented stoichiometric matrix (Orth et al., 2010). The steady-state feasible set for design **x** is

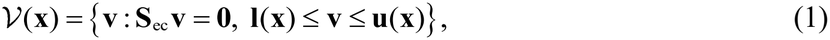

The bounds in Eq. (1) encode cultivation conditions, reaction capacities and edit-dependent limits on enzyme use. Total protein-pool capacity was fixed across designs. We used minimization of metabolic adjustment (MOMA) (Segre et al., 2002) to predict the phenotype of each design relative to a task-specific reference (Section 2.2).

For each accepted prediction, let *q*_P_ , *μ* and *q*_s_ denote the product secretion rate, specific growth rate and substrate uptake rate, respectively. Uptake was expressed as a nonnegative magnitude under both models’ exchange conventions. We sought Pareto-nondominated designs in X by minimizing the components of the objective vector

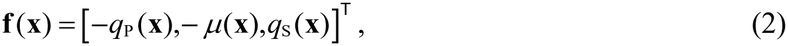

Product secretion and substrate uptake were expressed in mmol per gram of dry cell weight (gDW) per hour, and specific growth rate in h^−1^. We reported molar yield ( *q*_P_ / *q*_S_ , mol product per mol substrate) and edit count, a proxy for intervention burden, separately from the objectives in Eq. (2). The search operators promoted sparsity without imposing a cap on edit count (Section 2.4).

### 2.2. Genetic interventions and phenotype prediction

We computed one reference flux vector **v**^ref^ per task using parsimonious flux balance analysis (pFBA) (Lewis et al., 2010). COBRApy (Ebrahim et al., 2013) maximized growth, then minimized the sum of forward and reverse flux variables across all reactions in the augmented model at that growth rate. The stored vector was checked against the bounds and steady-state constraints of the unedited search model before evaluation and reused across algorithms and runs.

In *S. cerevisiae*, growth-based pFBA yielded zero 2-phenylethanol secretion without a product constraint. Following the production-constrained reference strategy of MetaStrain (Liao et al., 2026), we imposed an initial secretion interval of [2, 2.5] mmol gDW^-1^ h^-1^ for reference preparation only. Searches used the bounds in Section 2.5. In *Y. lipolytica*, the reference had zero citrate secretion under growth maximization without a citrate production requirement.

For gene *i* , enzyme use *e_i_* ≥ 0 equals the enzyme-draw flux in *S. cerevisiae* and the negative of the enzyme-usage flux in *Y. lipolytica*. The intervention baseline was *b_i_* = max(*e_i_*^ref^ , *ε_E_* ) , where *e_i_*^ref^ is reference enzyme use. The numerical floor *ε _E_* was 10^-8^ mmol enzyme gDW^−1^ in *S. cerevisiae* and 10^-8^ mg enzyme gDW^−1^ in *Y. lipolytica*. KO, KD and OE imposed the bounds

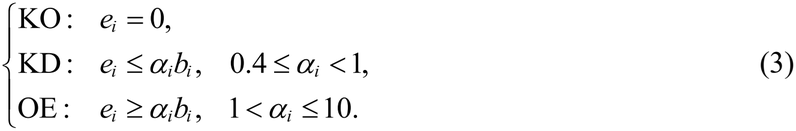

In Eq. (3), KD imposed an upper bound on modeled enzyme use and OE imposed a lower bound. The factor *α_i_* expresses intervention strength as a multiple of the modeled baseline *b_i_* . At near-zero reference use, KD could still restrict enzyme use while leaving the reference feasible. We set the corresponding enzyme-draw bound directly in *S. cerevisiae*. In *Y. lipolytica*, we applied the sign conversion and intersected the edited limits with the original bounds. In both models, edits acted solely through the enzyme-use bounds.

Under quadratic MOMA (Segre et al., 2002), the predicted state minimizes the squared distance from the reference over the feasible set in Eq. (1), giving

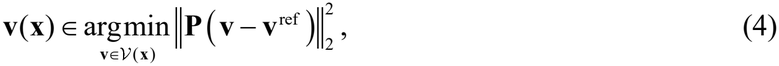

The linear map **P** specifies the fluxes used in the distance. For reactions with isoenzyme branches, we used the aggregate reaction flux in *S. cerevisiae* and summed the branch fluxes in *Y. lipolytica*. Unbranched reactions entered individually. Forward and reverse reactions contributed separate terms where the model encoded them as distinct reactions. Each unsplit reversible reaction contributed its net flux. Enzyme-use and protein-pool variables entered only through the model constraints.

We applied all edits jointly. If the reference satisfied every edited enzyme-use bound without an added tolerance, it attained zero distance in Eq. (4), and we returned its objective values directly. Otherwise, we solved the quadratic program in Gurobi (Gurobi Optimization, 2026). We accepted a solver result only if its status was optimal and all three objective fluxes were finite and satisfied their bounds to within 10^-9^. We also checked Gurobi’s unscaled solution quality attributes. The maximum bound and constraint violations (BoundVio and ConstrVio) each had to be at most 10^-9^, and the maximum unscaled primal constraint residual (ConstrResidual) at most 10^-8^. Rejected evaluations received a task-specific penalty (Section 2.5), even when the solver reported an optimum that failed a quality check. Each evaluated candidate counted once toward the function evaluation budget, including those assigned reference values or penalties.

### 2.3. Dual-agent construction of gene priorities

The Analyst agent and Reviewer agent rated each candidate gene’s relevance to the task without prescribing an edit direction. Both used the same LLM, gemini-3.8-flash (Google DeepMind, 2026), in separate sessions for each gene and stage (see supplementary materials).

#### 2.3.1. Evidence acquisition and initial prioritization

The Analyst used read-only tools for model inspection, UniProt (Consortium, 2025) and Kyoto Encyclopedia of Genes and Genomes (KEGG) (Kanehisa et al., 2025) annotation retrieval, PubMed (Haro et al., 2026) searches and, for *S. cerevisiae*, Saccharomyces Genome Database (SGD) (Engel et al., 2025) access. Coupling LLM reasoning with these tools enabled task-specific, traceable evidence retrieval beyond the LLM’s internal knowledge (Yao et al., 2022). The assessment considered how editing a gene could affect product secretion, growth or substrate uptake through mechanisms such as precursor supply, competing reactions or enzyme allocation. Both host assessments required evidence from the model reactions coupled to each enzyme. Reference fluxes were withheld because a reaction inactive in the reference state could carry flux after other interventions. For *S. cerevisiae*, an SGD annotation was also required. For *Y. lipolytica*, the Analyst used model protein accessions to retrieve annotations.

The Analyst assigned each gene an importance level from 1 (highest) to 5 (lowest) and a confidence rating, supported by source-linked claims. The rubric distinguished target-specific evidence from mechanistic inference and unresolved relevance; insufficient evidence warranted level 3 with low confidence (Table S1). Confidence reflected support for the relevance judgment.

#### 2.3.2. Evidence review and final prioritization

The Reviewer received the Analyst’s source-linked claims, an index of retrieved evidence and any reported tool errors. The Analyst’s importance level, confidence, rationale and proposed mechanisms were withheld to limit anchoring on the initial judgment (Dhuliawala et al., 2024). The Reviewer applied the same rubric and was instructed to check claims against saved responses, retrieving additional evidence for material gaps. Its instructions distinguished model-supported mechanisms from experimental findings and required it to check whether a reported effect was attributable to an individual edit or to the combination tested. Citations were restricted to evidence identifiers from responses read by the Reviewer. The shared LLM and overlapping evidence could still produce correlated errors.

DuoSparse checked the Reviewer’s accepted ratings against the task context and candidate-gene order, then froze the complete prior in place of SparseEA2’s numerical single-gene scores. Tournaments compared genes by importance level (1 highest), using confidence (high, medium, low) to break ties (Section 2.4).

### 2.4. Prior-guided sparse evolutionary search

DuoSparse used the two-layer representation of SparseEA (Tian et al., 2019) and the grouped variation operators of SparseEA2 (Zhang et al., 2023). The binary vector **m**∈{0, 1}*^D^* (Mask) selected the genes to edit. At each selected position, the continuous vector **d** ∈[0, 1]*^D^* (Dec) specified the intervention type (KO, KD or OE) and, for KD or OE, its strength (Section 2.2). A zero mask entry left the gene unedited while preserving its Dec value for subsequent variation.

We sampled initial Dec values independently and uniformly on [0, 1] . For each mask, we ran *k* = ⌈*U* min(*K*, *D*)⌉ binary tournaments, with *U∼* U(0,1) and *K* =12 . Each tournament drew two genes with replacement from all *D* candidates and favoured activation of the gene ranked higher by the frozen prior (Section 2.3). Repeated winners could yield fewer than *k* distinct edits. The cap applied only at initialization. Across all methods, one initial population slot and one evaluation were allocated to the unedited design.

Parents were selected by binary tournaments on nondominated rank and crowding distance. After simulated binary crossover (SBX), we ranked each offspring’s Dec coordinates by value before clipping and assigned them to four groups. One uniformly sampled group underwent polynomial mutation with a shared random variate. Mask crossover considered positions where the parental masks differed, and mask mutation was restricted to the selected Dec group. Each mask operator randomly chose addition or deletion, then used a tournament to change at most one eligible position. These tournaments favoured higher-priority additions and lower-priority deletions.

All methods used edit-aware duplicate detection before phenotype evaluation. Designs were compared by edited gene, intervention type and encoded KD or OE strength, so equivalent encodings consumed at most one evaluation per batch. Distinct edit schemes with identical objective values remained eligible for selection because their enzyme-use bounds could constrain subsequent combinations differently. Survivors were selected from the parents and evaluated offspring by nondominated rank and crowding distance. Further details of decoding, duplicate detection and operator settings are available (see supplementary materials).

### 2.5. Benchmark tasks and comparative experimental design

We modelled 2-phenylethanol production from glucose in *S. cerevisiae* with the Yeast8-based ecYeastGEM batch model (Lu et al., 2019) and citrate production from glycerol in *Y. lipolytica* with the base eciYali5-GEM (De Biaggi et al., 2026). We selected citrate for its potential as a leaching reagent in rare earth extraction (Zhao et al., 2025). Within each task, all configurations used the same model, reference phenotype and candidate-gene order; task conditions and algorithm-specific search settings are given in Tables S2 and S3, respectively.

In the *S. cerevisiae* task, NSGA-II (Deb et al., 2002) was compared with eight sparse search configurations. For the baselines labelled SparseEA and SparseEA2, gene priorities were derived from numerical evaluations of single-gene perturbations. To assess the effect of the search backbone, the same Reviewer ratings were applied to SparseEA (SparseEA-Dual) and SparseEA2 (DuoSparse). Within each backbone, the dual-agent configuration was compared with its Analyst-only counterpart (-Single) to assess the contribution of evidence review. In the -Shuffled controls, the Reviewer’s importance–confidence pairs were randomly reassigned across genes to test the effect of gene-specific assignment. In *Y. lipolytica*, both numerical baselines and both dual-agent configurations were evaluated using task-specific scores.

We included ten independently seeded runs per configuration, with *N* = *λ* = 200 and 50,000 total function evaluations (FE) per run. In numerical-prior runs, single-gene prescoring used 5*D* FE, leaving 45,160 search FE in *S. cerevisiae* and 46,600 in *Y. lipolytica*. Agent-based configurations and NSGA-II used all 50,000 FE for search, including initialization. We compared the strategies under a common budget of model-based candidate evaluations, including numerical prescoring. Model and reference preparation, agent-based scoring and offline re-evaluation fell outside the FE budget.

After each run, we rebuilt the evaluator from the recorded inputs and solver settings and re-evaluated every saved final nondominated design. We retained candidates that passed the checks in Section 2.2, reproduced all three stored objectives within the prescribed tolerances (see supplementary materials) and remained nondominated after exact sorting of the reproduced objective vectors. These complete run-level fronts underlie the endpoint comparisons.

### 2.6. Performance assessment and statistical analysis

Let 𝒫*_r_* denote the retained designs from run *r* . Within each task, we pooled the retained objective vectors across all included runs to obtain the minimum *L_j_* and maximum *U _j_* for each objective in Eq. (2). Using Δ *_j_* = *U _j_* − *L_j_* for a varying objective and Δ *_j_* = 1 for a constant objective, we normalized each value as

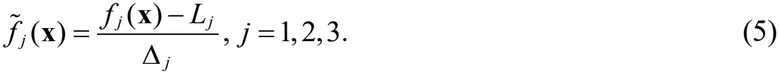

We applied this scale to all configurations and saved trajectories without clipping. The normalized vectors of run *r* form 𝒜*_r_* . Our primary indicator, hypervolume (HV), measured the volume dominated by 𝒜*_r_* up to the reference point **h** = (1.1, 1.1, 1.1) (Zitzler & Thiele, 1999).

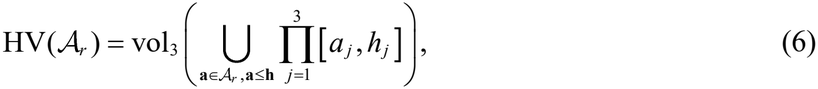

Higher HV indicates better objective-space coverage. We extracted the distinct nondominated vectors from the pooled objectives for each task and normalized them using Eq. (5) to obtain the empirical reference front *R* . The modified inverted generational distance (IGD^+^) measured proximity to these observed trade-offs (Ishibuchi et al., 2015).

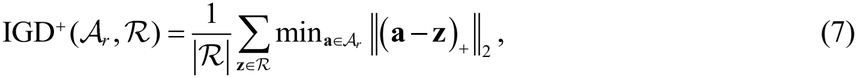

Here (·)_+_ takes the componentwise maximum with zero. Lower IGD^+^ indicates closer agreement with the empirical front. For the definitions of conventional IGD and the composite indicator of convergence, sparsity and diversity (CSD) (Su et al., 2022), see supplementary materials. We quantified intervention burden using the actual number of edited genes,

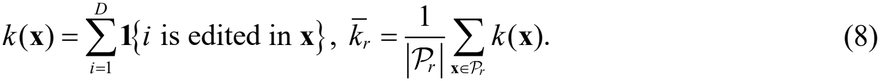

Mean edit count was calculated across retained designs within each run; each design’s molar yield was calculated as product secretion divided by substrate uptake. On each run front, we recorded maximum product secretion and maximum molar yield separately because different designs could attain them. For *S. cerevisiae*, we also recorded maximum growth and minimum glucose uptake. For *Y. lipolytica*, we recorded minimum glycerol uptake, growth at maximum citrate secretion and the highest citrate secretion observed at specified minimum growth rates. Post hoc edit-count thresholds characterized production at low intervention burdens in both tasks (see supplementary materials). We tracked each generation’s nondominated front against cumulative FE, including numerical prescoring. Using each run as the statistical unit, we summarized continuous endpoints as mean (sample SD) across ten independent runs per configuration.

We compared DuoSparse with each control using two-sided Mann–Whitney U tests at *α* = 0.05 (Mann & Whitney, 1947). Tests covered all metrics in Tables 1 and 2 and maximum 2-phenylethanol secretion. For additional comparisons within SparseEA, see supplementary materials.

**Table 1.** Multi-objective performance for glucose-to-2-phenylethanol strain design in *S. cerevisiae*.

| **Algorithm** | **HV ↑** | **IGD<sup>+</sup> ↓** | **IGD ↓** | **CSD ↓** | **Mean edits ↓** | **Maximum molar yield (mol mol<sup>−1</sup>) ↑** |
|---|---|---|---|---|---|---|
| NSGA-II | 0.2831 (0.0175) − | 0.0346 (0.0088) − | 0.0452 (0.0085) − | 60.03 (15.66) − | 36.62 (3.20) − | 0.2473 (0.0709) − |
| SparseEA | 0.1779 (0.0367) − | 0.1352 (0.0617) − | 0.1822 (0.1037) − | 77.35 (31.47) − | 22.18 (5.36) − | 0.1358 (0.0131) − |
| SparseEA2 | 0.2339 (0.0573) − | 0.0808 (0.0666) − | 0.1095 (0.1032) − | 51.05 (28.87) − | 20.26 (3.55) − | 0.1612 (0.0626) − |
| SparseEA-Single | 0.2878 (0.0186) − | 0.0346 (0.0097) − | 0.0454 (0.0101) − | 12.52 (6.21) ≈ | 13.42 (2.21) − | 0.2474 (0.1040) ≈ |
| SparseEA-Dual | 0.2960 (0.0097) − | 0.0290 (0.0049) − | 0.0400 (0.0042) − | **11.61** (5.04) ≈ | 13.08 (1.85) − | 0.2413 (0.0675) − |
| SparseEA-Shuffled | 0.2812 (0.0251) − | 0.0365 (0.0134) − | 0.0470 (0.0115) − | 33.84 (30.42) − | 17.62 (5.79) − | 0.2326 (0.0906) − |
| SparseEA2-Single | 0.2857 (0.0433) ≈ | 0.0447 (0.0496) ≈ | 0.0639 (0.0750) ≈ | 13.33 (19.67) ≈ | 11.64 (1.81) ≈ | 0.2562 (0.0842) − |
| SparseEA2-Shuffled | 0.2702 (0.0524) − | 0.0503 (0.0540) ≈ | 0.0720 (0.0811) − | 34.65 (25.06) − | 13.21 (2.24) − | 0.2287 (0.0963) ≈ |
| DuoSparse | **0.3119** (0.0098) | **0.0222** (0.0057) | **0.0346** (0.0049) | 12.48 (18.63) | **11.22** (1.43) | **0.3150** (0.0649) |
| +/−/≈ | 0/7/1 | 0/6/2 | 0/7/1 | 0/5/3 | 0/7/1 | 0/6/2 |

Note: Values are mean (sample SD; *n* = 10 runs). Bold indicates the best mean. +/−/ ≈ denote significantly better/worse/not significantly different performance relative to DuoSparse (two-sided Mann–Whitney U test, *p* < 0.05).

**Table 2.** Multi-objective performance and predicted production characteristics for glycerol-to-citrate strain design in *Y. lipolytica*.

| **Algorithm** | **HV ↑** | **IGD<sup>+</sup> ↓** | **Mean edits ↓** | **Maximum citrate secretion ↑<br>(mmol gDW<sup>−1</sup> h<sup>−1</sup>)** | **Maximum molar yield ↑<br>(mol mol<sup>−1</sup>)** | **Maximum secretion with ≤10 edits ↑<br>(mmol gDW<sup>−1</sup> h<sup>−1</sup>)** |
|---|---|---|---|---|---|---|
| SparseEA | 0.1927 (0.0133) − | 0.0381 (0.0066) − | 20.26 (2.53) − | 3.836 (0.385) − | 0.4179 (0.0075) ≈ | 2.182 (1.714) − |
| SparseEA2 | 0.1994 (0.0151) − | 0.0353 (0.0089) − | 17.94 (2.29) − | 4.060 (0.209) ≈ | 0.4196 (0.0099) ≈ | 2.544 (1.198) − |
| SparseEA-Dual | 0.2143 (0.0154) ≈ | 0.0307 (0.0075) ≈ | 14.23 (1.81) − | 4.047 (0.275) ≈ | 0.4190 (0.0100) ≈ | 3.505 (0.699) ≈ |
| DuoSparse | **0.2220** (0.0176) | **0.0269** (0.0057) | **12.40** (1.55) | **4.148** (0.256) | **0.4243** (0.0061) | **3.862** (0.588) |
| +/−/≈ | 0/2/1 | 0/2/1 | 0/3/0 | 0/1/2 | 0/0/3 | 0/2/1 |

Note: Values are mean (sample SD; *n* = 10 runs). Bold indicates the best mean. +/−/ ≈ denote significantly better/worse/not significantly different performance relative to DuoSparse (two-sided Mann–Whitney U test, *p* < 0.05).

## 3. Results and discussion

### 3.1. The DuoSparse framework

DuoSparse incorporated a dual-agent AI system that gathered biological evidence using tools for literature retrieval, database access and model inspection. The agents used task-specific reasoning and evidence review to construct reusable, direction-free gene priorities for sparse multi-objective search, while ecGEMs evaluated complete intervention plans (Fig. 1). This distinction matters because an edit that preserves reference feasibility may still constrain flux redistribution when other interventions exclude the reference state. We applied the same edit encoding and sparse search operators to two yeast models. Separate task-specific priors covered all 968 editable enzyme genes for 2-phenylethanol production from glucose in *S. cerevisiae* and all 680 for citrate production from glycerol in *Y. lipolytica*.

**Fig. 1.**
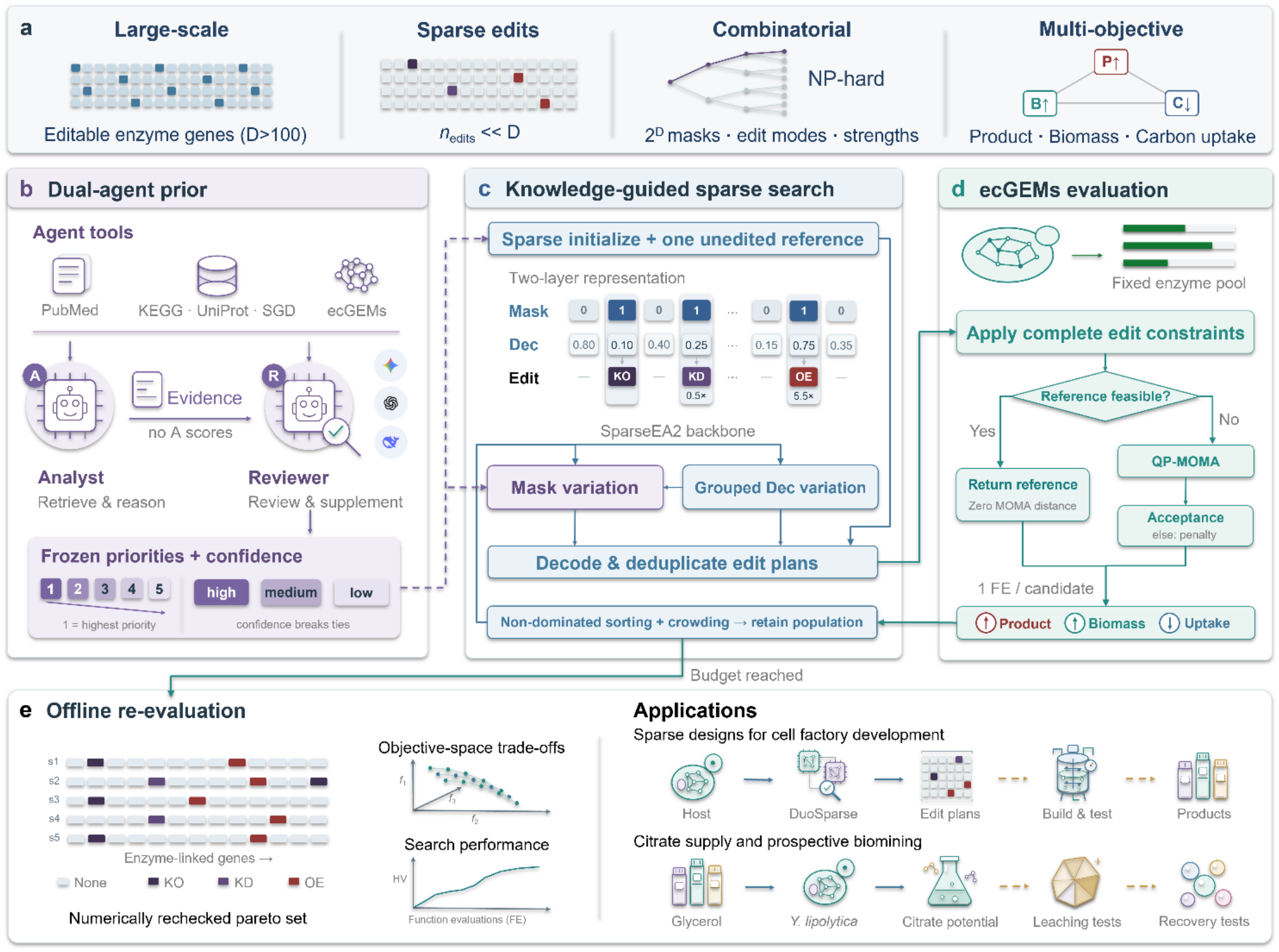
The DuoSparse framework for dual-agent-guided sparse multi-objective strain design. (a) Large-scale combinatorial design with sparse interventions and competing objectives for product secretion, growth and substrate uptake. (b) Evidence retrieval and reasoning by the Analyst, followed by verification and supplementary retrieval by the Reviewer, generate frozen gene priorities and confidence ratings. (c) Prior-guided SparseEA2 search uses Mask to select genes and Dec to encode intervention types and strengths. (d) ecGEMs evaluate complete edit combinations, returning the reference phenotype when the reference state remains feasible and using QP-MOMA otherwise. (e) Final-candidate re-evaluation, performance assessment and prospective applications in cell factory and bioleachant development. Abbreviations: KO, knockout; KD, knockdown; OE, overexpression; QP-MOMA, quadratic programming formulation of minimization of metabolic adjustment; FE, function evaluation; HV, hypervolume.

The Analyst assembled the evidence and proposed initial ratings. The Reviewer assessed the source-linked claims, sought further evidence as needed and assigned importance and confidence ratings without seeing the Analyst’s ratings (Fig. 1b). These ratings replaced numerical single-gene scores in the gene-selection tournaments of SparseEA2 (Zhang et al., 2023), with confidence breaking ties in importance. The full model-evaluation budget was thus available for search, and each task’s frozen prior was reused across runs without further LLM calls. The prior favoured higher-priority genes during initialization and addition and lower-priority genes during removal. All genes remained eligible. The coupled mask and continuous variables allowed the search to vary target combinations, intervention types and the strengths of KD and OE (Fig. 1c).

For each complete edit plan, the host model predicted product secretion, growth and substrate uptake under a fixed protein-pool capacity (Fig. 1d). Nondominated rank and crowding distance derived from these predictions guided survival and parent selection for the next generation. Distinct plans with identical objective values remained eligible because duplicates were identified by their edits.

At the end of each run, we re-evaluated the final candidates and retained the nondominated plans with reproducible predictions (Fig. 1e). Strain designers can thus compare predicted production at a specified growth requirement or edit limit. In the citrate task, this comparison can inform strain selection for a prospective biomining application in which citric acid serves as the leaching agent.

### 3.2. Multi-objective performance and component contributions

Table 1 summarizes performance of all nine configurations. In the 968-gene *S. cerevisiae* task, DuoSparse achieved 10.2% higher mean HV and 35.9% lower mean IGD⁺ than NSGA-II, indicating better coverage of the predicted trade-offs among 2-phenylethanol secretion, growth and glucose uptake (Fig. 2a). Although edit count was not an optimization objective, retained DuoSparse designs averaged 11.22 edited genes, compared with 36.62 for NSGA-II, a 69.4% reduction (Fig. 2d).

**Fig. 2.**
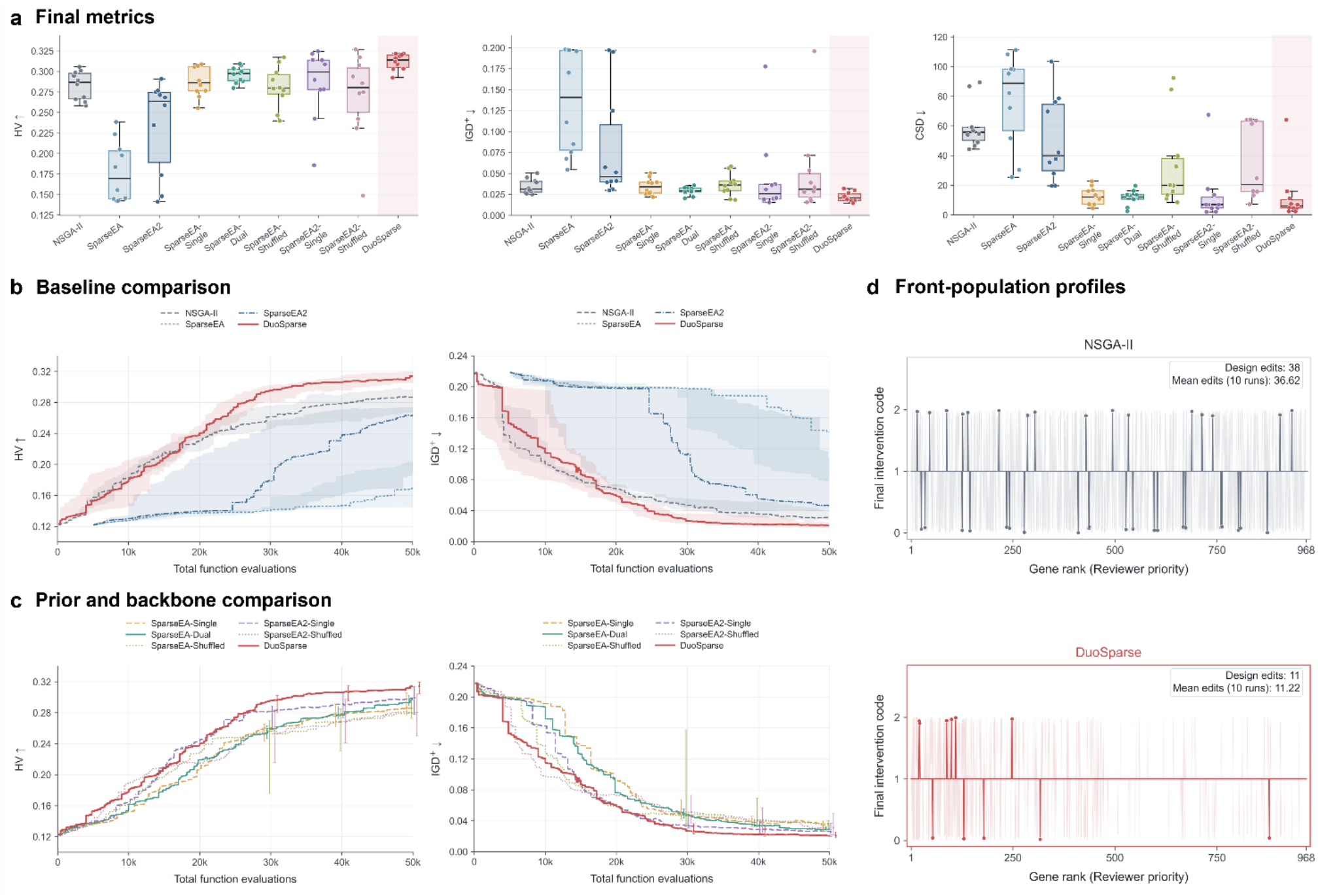
Multi-objective performance and intervention sparsity in the *S. cerevisiae* task. (a) Final hypervolume (HV), modified inverted generational distance (IGD⁺) and convergence, sparsity and diversity (CSD) indicator across nine configurations at 50,000 total function evaluations (FE). Boxes show medians and interquartile ranges (IQRs); whiskers extend to the most extreme observations within 1.5 IQR of the box limits. Points represent ten independent runs per configuration; background shading identifies DuoSparse. (b) Median HV and IGD⁺ trajectories for DuoSparse, NSGA-II and the two numerically prescored sparse baselines, with IQR bands. (c) Median trajectories for six configurations using agent-derived priors, with IQR error bars at 30,000, 40,000 and 50,000 FE, offset horizontally for visibility. Trajectories use saved generation fronts; total FE includes numerical prescoring where applicable. (d) Final intervention codes for all 200 retained designs (faint) and one highlighted design from a selected run of each method. Runs and highlighted designs were selected using median-based edit-count rankings (see supplementary materials). Insets report highlighted-design edit counts and averages of run-level mean edit counts across ten runs.

DuoSparse outperformed NSGA-II and both numerically prescored sparse baselines on all assessed metrics, including maximum secretion rate (two-sided Mann–Whitney U tests, *p* < 0.05 , Table S4). Across all nine configurations, DuoSparse achieved the best mean for five of six metrics (Table 1). SparseEA-Dual, which also used our dual-agent prior to guide sparse search, achieved the lowest mean CSD. At 30,000 total FE, the current fronts from DuoSparse runs already had a higher median HV (0.2957 vs 0.2869) and a lower median IGD^+^ (0.0269 vs 0.0313) than those from NSGA-II runs at 50,000 FE (Fig. 2b). DuoSparse led all nine configurations on both median indicators at the 30,000-, 40,000- and 50,000-FE checkpoints (Fig. 2b, c).

On both sparse backbones, searches using the dual-agent prior achieved higher mean HV, lower mean IGD^+^ and fewer edits per design than searches using numerical scores. This comparison reflects both the information in the prior and the budget available for search. Numerical prescoring accounted for 4,840 FE per run, leaving 45,160 for search, while the agent-guided configurations used all 50,000 FE for search. At equal search budgets, SparseEA-Dual averaged 13.08 edits per design, compared with 17.62 when the same ratings were shuffled across genes (SparseEA-Shuffled, *p* = 0.0376 , Table S4). With the same dual-agent prior, DuoSparse increased mean HV by 5.4% and reduced mean edit count by 14.2% relative to SparseEA-Dual (both *p* < 0.05 , Table S4).

On the SparseEA2 backbone, shuffling the Reviewer’s paired importance and confidence ratings across genes (SparseEA2-Shuffled) reduced mean HV from 0.3119 to 0.2702 and increased the mean edit count from 11.22 to 13.21 at the same search budget (both *p* < 0.05 ). The mean run-level maximum predicted 2-phenylethanol secretion rate was also higher with the original assignments (3.345 (0.179) vs 2.819 (0.535) mmol gDW^-1^ h^-1^ , *p* = 0.0173 , Table S4). Compared with the Analyst prior (SparseEA2-Single), the Reviewer prior increased the mean run-level maximum molar yield from 0.2562 to 0.3150 mol mol^−1^ ( *p* = 0.0257 ), the only significant difference between these two configurations (Table S4). These comparisons support contributions from both the search backbone and the gene-specific assignment of priorities.

Relative to NSGA-II, DuoSparse achieved a 10.1% higher mean maximum 2-phenylethanol secretion rate and a 27.4% higher mean maximum molar yield, with the two maxima determined separately within each run. Higher secretion involved a growth trade-off. Across all 90 final fronts, the highest predicted secretion rate among designs that maintained at least the reference growth rate was 2.00 mmol gDW^-1^ h^-1^ , equal to the reference secretion rate.

### 3.3. Biological priors and combinatorial strain designs

The Reviewer assigned higher priority than the Analyst to 80 of the 968 genes, lower priority to 18 and the same priority to 870 (Fig. 3a). Confidence ratings differed for 344 genes, and the two agents differed in at least one rating for 407. For *LEU2*, the Reviewer corrected the Analyst’s attribution of a 13.21% decrease in 2-phenylethanol production to *LEU2* deletion: (Li et al., 2018) reported this value for homozygous *LEU1* deletion and described a similar decrease for *LEU2*. The Reviewer assigned *LEU2* level 1 and the Analyst level 2, both with medium confidence. For *ARO1*, both assigned level 1, but the Reviewer assigned lower confidence (medium vs high) because the cited study examined mandelic and 4-hydroxymandelic acid production (Reifenrath & Boles, 2018). Table S5 gives the supporting evidence.

**Fig. 3.**
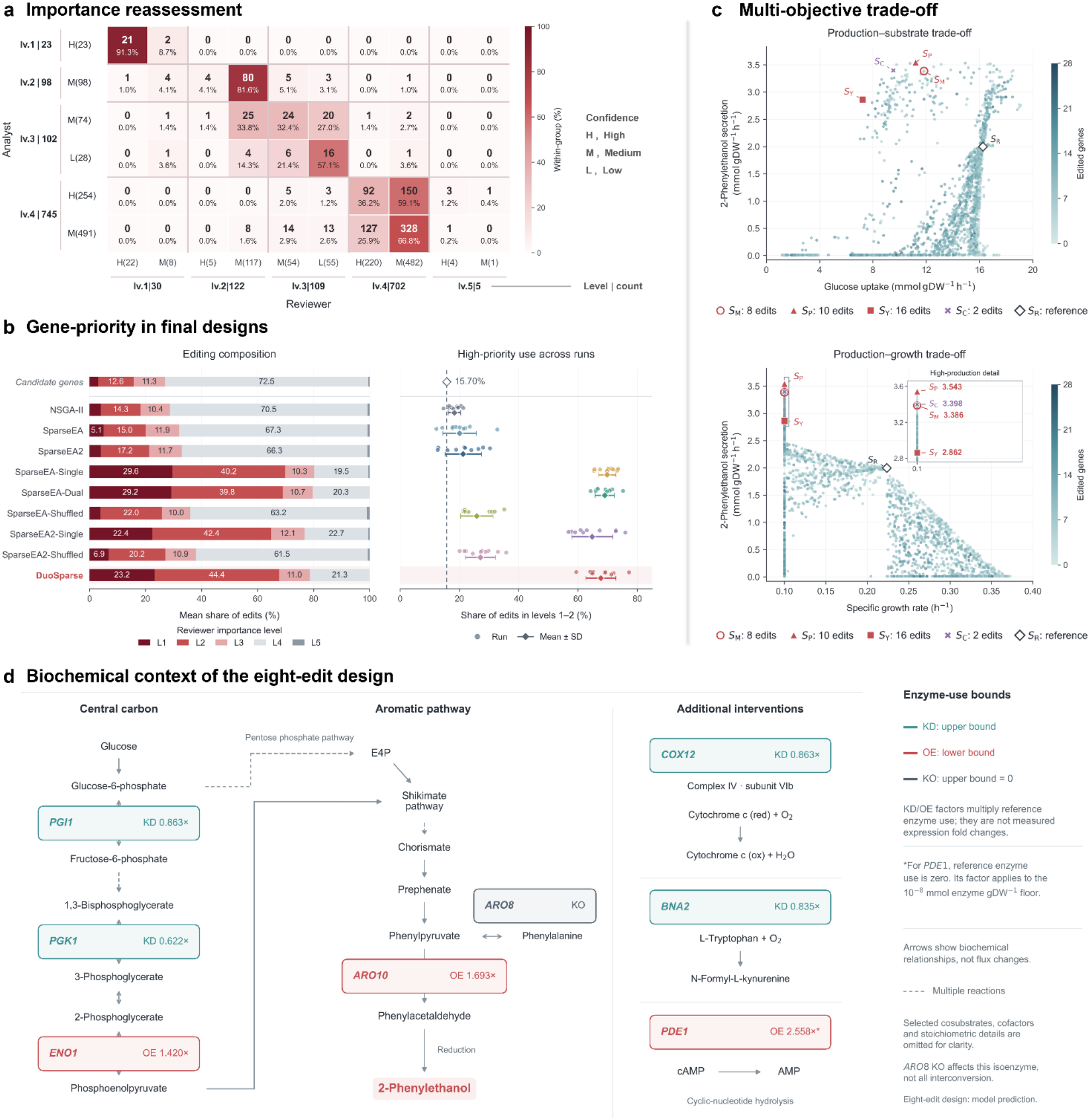
Biological priors and combinatorial strain designs in the *S. cerevisiae task*. (a) Analyst–Reviewer rating transitions for 968 genes. Cells show counts and percentages within each Analyst importance–confidence group. Level 1 indicates the highest priority. (b) Edit composition classified using the original Reviewer ratings for all configurations. Left, mean run-level proportions by priority level, with candidate-gene composition shown for reference. Each edited gene contributes once per design, and runs receive equal weight. Right, individual run proportions in levels 1–2 and mean ± sample standard deviation across ten runs. The dashed line marks the corresponding candidate-gene fraction (15.70%). (c) Secretion versus glucose uptake and growth for 2,000 retained DuoSparse designs pooled across ten runs, coloured by edit count. *S***_M_** denotes the selected eight-edit case; *S***_P_** and *S***_Y_** maximize secretion and molar yield among DuoSparse designs, respectively. *S***_C_** is the SparseEA2-Single comparator, and *S***_R_** is the reference. (d) Biochemical locations of the eight interventions in *S***_M_** . Factors specify enzyme-use bounds; arrows depict biochemical relationships, with dashed arrows summarizing multiple reactions. All design phenotypes are model predictions.

Genes at Reviewer levels 1–2 comprised 15.70% of the candidate set (152/968) and accounted for 67.65 ±5.06% of edit occurrences in the retained DuoSparse designs (mean ±SD across ten runs, Fig. 3b). On this common scale, the proportions were 64.76 ±6.92% for SparseEA2-Single and 21.25 ± 6.13% for numerically prescored SparseEA2. In SparseEA2-Shuffled, 58.84 ± 7.71% of edits occurred in genes assigned high priority by the shuffled prior, while 27.05 ±5.06% occurred in genes originally rated high by the Reviewer.

All ten DuoSparse runs yielded a design with predicted 2-phenylethanol secretion above 3 mmol gDW^-1^ h^-1^ . When the same threshold was applied to designs with 1–10 edits, eight runs qualified, compared with five for SparseEA2-Single, four for SparseEA2-Shuffled and none for numerically prescored SparseEA2 (ten runs each, Table S6). Among the 2,000 retained DuoSparse designs, the ten-edit *S***_p_** maximized secretion and the sixteen-edit *S***_Y_** maximized molar yield (Fig. 3c; see supplementary materials). Both reached the growth floor of 0.100 h^−1^. Predicted secretion and glucose uptake were 3.543 and 11.20 mmol gDW^-1^ h^-1^ for *S***_p_** , compared with 2.862 and 7.23 for *S***_Y_** . The proportionally lower glucose uptake of *S***_Y_** accounted for its higher yield (0.3958 vs 0.3164 mol 2-phenylethanol per mol glucose).

We selected the eight-edit design *S***_M_** retrospectively to examine a combination spanning several pathways. Its predicted secretion of 3.386 mmol gDW^-1^ h^-1^ was 69.3% above the production-constrained reference ( *S***_R_** ), and its molar yield of 0.2861 was 2.32 times the reference yield. Growth was at the same floor of 0.100 h^−1^, compared with 0.2236 h^−1^ for *S***_R_** . At similar growth, the two-edit SparseEA2-Single comparator *S***_C_** attained slightly higher secretion (3.398 mmol gDW^-1^ h^-1^ ) with lower glucose uptake (9.52 vs 11.83 mmol gDW^-1^ h^-1^ ).

In *S***_M_** , *ARO8* knockout removes one of the aminotransferases that interconvert phenylalanine and phenylpyruvate. This deletion can promote 2-phenylethanol formation in yeast grown on glucose with ammonium as the sole nitrogen source (Romagnoli et al., 2015). Shen et al. (Shen et al., 2016) combined this deletion with overexpression of *ARO10*, which encodes a phenylpyruvate decarboxylase, to produce 2-phenylethanol from glucose. This provides experimental precedent for the two edits in *S***_M_** (Fig. 3d). Three other edits target the supply routes for shikimate pathway precursors. *PGI1* knockdown acts at the glucose-6-phosphate branch shared with the pentose phosphate pathway, which supplies erythrose 4-phosphate. *PGK1* knockdown and *ENO1* overexpression alter enzyme-use bounds in lower glycolysis, which supplies phosphoenolpyruvate. Hassing et al. (Hassing et al., 2019) demonstrated the relevance of precursor supply to 2-phenylethanol production by engineering central carbon and aromatic metabolism. The remaining edits affect respiratory complex IV (*COX12* knockdown), tryptophan catabolism (*BNA2* knockdown) and cyclic nucleotide hydrolysis (*PDE1* overexpression). Because reference *PDE1* use was zero, its lower bound used the numerical floor in Eq. (3). The model represents hydrolysis without downstream cAMP signalling (Table S7).

Seven of the eight targets in *S***_M_** had Reviewer priority levels 1–2. Five of the eight fell outside the study’s original 52-gene shortlist (Table S7). That screen used enzyme-constrained flux scanning with enforced objective function (ecFSEOF), which identifies candidate targets from changes in enzyme use as product flux increases (Domenzain et al., 2025). Four of the five genes outside the shortlist (*PGK1*, *ENO1*, *COX12* and *BNA2*) had level 2 priority, while *PDE1* had level 4. *S***_P_** and *S***_Y_** also contained four and twelve targets outside the shortlist, respectively. In *S***_M_** , the search thus combined established aromatic-pathway edits with high-priority genes beyond the shortlist and a lower-priority candidate that remained eligible under the soft prior.

### 3.4. Cross-task evaluation of glycerol-to-citrate production in *Yarrowia lipolytica*

For the *Y. lipolytica* glycerol–citrate task, we adapted the evidence tools, prompts and model interface while retaining the edit representation and sparse search operators. Host-specific tools provided model context, retrieved UniProt and KEGG annotations using model protein accessions, and supported targeted PubMed searches. Task-specific prompts directed the Analyst and Reviewer to assess glycerol utilization, citrate secretion, growth trade-offs and enzyme-resource allocation under the specified cultivation conditions. Interventions were mapped to enzyme-use constraints in eciYali5-GEM (De Biaggi et al., 2026), with newly constructed priorities guiding search across all 680 editable enzyme genes (Fig. 4a).

**Fig. 4.**
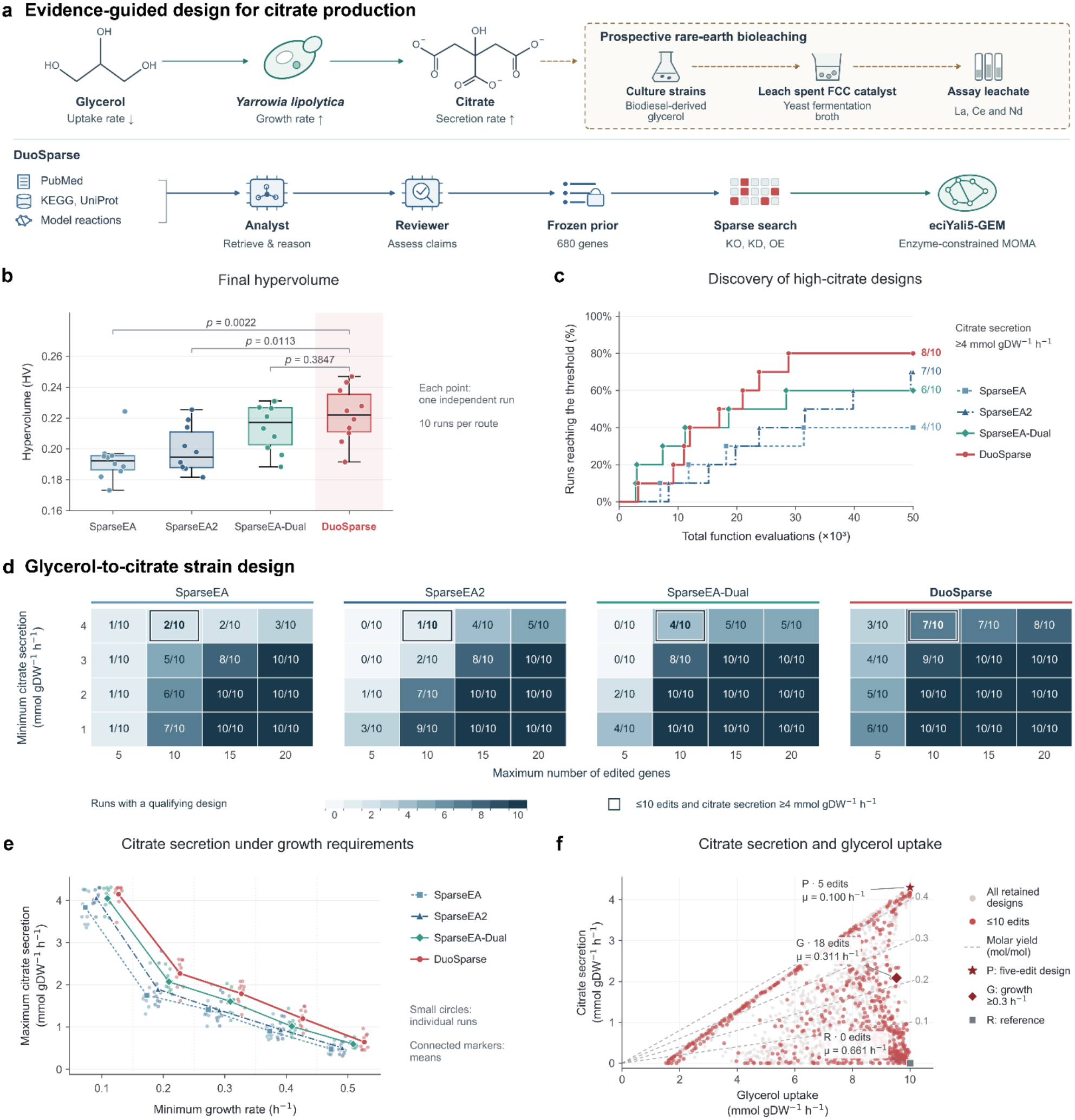
Cross-task evaluation of DuoSparse for glycerol-to-citrate production in *Y. lipolytica*. (a) Task-specific prior construction, sparse search and model-based phenotype evaluation; the dashed box indicates prospective cultivation and bioleaching experiments. (b) Final HV at 50,000 total FE. Points represent ten independent runs per configuration. Boxes show medians and interquartile ranges (IQRs); whiskers extend to the most extreme observations within 1.5 IQR of the box limits. Brackets report p-values from two-sided Mann–Whitney U tests against DuoSparse. (c) Cumulative proportion of runs discovering a design with citrate secretion ≥4 mmol gDW⁻¹ h⁻¹, based on first attainment on saved search fronts. All ten runs remain in the denominator. Total FE includes numerical prescoring where applicable. (d) Counts of runs retaining at least one design that simultaneously satisfies the indicated edit limit and secretion threshold on the re-evaluated final front. (e) Run-level maximum secretion at each minimum growth requirement, without an edit limit. Small points represent runs; connected markers show means. Horizontal offsets separate configurations. (f) Citrate secretion and glycerol uptake for 2,000 retained DuoSparse designs pooled across ten runs, highlighting those with ≤10 edits. Dashed lines indicate citrate-to-glycerol molar yields. Within DuoSparse, P maximizes secretion, G maximizes secretion subject to growth ≥0.3 h⁻¹, and R denotes the reference. All phenotypes are model predictions. FCC, fluid catalytic cracking.

At 50,000 total FE per run, including numerical prescoring where applicable, DuoSparse achieved the highest mean HV (0.2220) and lowest mean IGD^+^ (0.0269) across ten runs per configuration (Table 2). Additional IGD and CSD results and counts of runs meeting the citrate threshold are reported in Table S8. Its mean HV was 15.2% higher than that of numerically prescored SparseEA and 11.3% higher than that of numerically prescored SparseEA2 ( *p* = 0.0022 and *p* = 0.0113 , respectively, Fig. 4b). On both backbones, designs averaged fewer edits with the Reviewer prior than with numerical prescoring (12.40 vs 17.94 for SparseEA2 and 14.23 vs 20.26 for SparseEA). DuoSparse also achieved lower IGD⁺ than both numerically prescored baselines and a lower mean edit count than all three comparators (all *p* < 0.05 ; Table 2, Table S9).

By 28,800 total FE, eight of ten DuoSparse runs had found a design with predicted citrate secretion of at least 4 mmol gDW^-1^ h^-1^ . By 50,000 FE, four to seven runs per comparator had reached this threshold (Fig. 4c; see supplementary materials). On the re-evaluated final fronts, adding a ten-edit limit reduced the number of qualifying runs from eight to seven for DuoSparse and from seven to one for numerically prescored SparseEA2. SparseEA and SparseEA-Dual met both requirements in two and four runs, respectively (Fig. 4d). Within this edit limit, mean run-level maximum citrate secretion was 3.862 mmol gDW^-1^ h^-1^ for DuoSparse, compared with 2.182 for SparseEA ( *p* = 0.0173 ) and 2.544 for SparseEA2 ( *p* = 0.0046 ; Table 2, Table S9). DuoSparse thus increased the frequency of retaining high-secretion candidates within a defined intervention budget.

In all 40 runs, the highest-secretion design had a predicted growth rate near the model’s lower bound of 0.1 h^−1^. DuoSparse had the highest mean run-level maximum secretion at each of the five growth thresholds. Its mean maximum was 4.148 mmol gDW^-1^ h^-1^ at the growth floor and fell to 1.792 and 0.646 when retained designs were required to sustain growth of at least 0.3 and 0.5 h^−1^, respectively (Fig. 4e; see supplementary materials). Repeated-batch cultures of *Y. lipolytica* on glycerol showed distinct phases of biomass formation and citrate production (Makri et al., 2010), supporting the use of both growth and secretion as strain selection criteria. Of the 2,000 retained DuoSparse designs, 730 had at most ten edits (Fig. 4f). A five-edit design attained the highest predicted citrate secretion for DuoSparse (4.302 mmol gDW^-1^ h^-1^ ) at a growth rate of 0.100 h^−1^. Among designs with growth of at least 0.3 h^−1^, an 18-edit design attained the highest secretion (2.086 mmol gDW^-1^ h^-1^ ) at 0.311 h^−1^ (see supplementary materials). Glycerol uptake was only 4.7% lower in the 18-edit design (9.53 vs 10.00 mmol gDW^-1^ h^-1^ ), yet its molar yield was approximately half that of the five-edit design (0.2188 vs 0.4302 mol citrate per mol glycerol).

For bioleachant production, the five-edit design merits testing for its high predicted citrate yield on glycerol, with the 18-edit design as a higher-growth comparator. Azevedo et al. (Azevedo et al., 2019) used broth from *Y. lipolytica* grown on biodiesel-derived glycerol to leach La, Ce and Nd from spent fluid catalytic cracking catalysts. In tests on ion-adsorption rare-earth ore, Zhao et al. (Zhao et al., 2024) found that broth impurities limited leaching and that pH and lixiviant concentration affected rare-earth–citrate speciation in citrate salt solutions. The frozen prior influences which designs are found, and their predicted phenotypes depend on enzyme-capacity estimates and the MOMA reference state. These results support the transfer of evidence-guided sparse search to a second yeast host and production task, with candidate selection informed by growth and intervention requirements. Cultivation on biodiesel-derived glycerol, followed by measurements of citrate titre, broth pH and element-specific leaching efficiencies, would assess the candidates’ potential for bioleachant supply. The complete interventions in both designs are listed in Table S10.

## 4. Conclusions

DuoSparse advances large-scale sparse strain design by integrating dual-agent evidence review with multi-objective evolutionary search. Task-specific biological priors focus exploration on promising genes without narrowing the model-supported candidate set. The inclusion of targets beyond the initial shortlist in selected designs illustrates the value of prioritization without exclusion.

For 2-phenylethanol production from glucose in *S. cerevisiae*, DuoSparse improved coverage of the predicted trade-offs among secretion, growth and glucose uptake relative to NSGA-II and both numerically prescored sparse baselines under matched total model-evaluation budgets. Its retained designs averaged 69.4% fewer edited genes than those of NSGA-II. At the same search budget, shuffling the dual-agent ratings across genes reduced mean hypervolume and increased mean edit count, showing that gene-specific prioritization improved sparse search.

We applied the same search operators to citrate production from glycerol in *Y. lipolytica* with a new task-specific prior and an adapted model interface. DuoSparse more consistently identified designs combining high predicted secretion with few edits than numerically prescored sparse methods. These results support applicability across two yeast production tasks. The resulting secretion–growth trade-offs inform candidate selection according to production, growth and intervention requirements, linking optimization outcomes to experimental priorities. The citrate candidates provide a basis for developing glycerol-derived bioleachants for rare-earth recovery, with targeted fermentation and leaching studies as the next step towards biomining applications.

## Supporting information

Supplementary Material for DuoSparse

## Acknowledgement

This work was supported by the National Major Scientific Instruments and Equipments Development Project of National Natural Science Foundation of China (32327801).

## Data and code availability

The DuoSparse source code and supporting data are available at the public repository: https://github.com/MBLiao/DuoSparse.

## E-supplementary information

E-supplementary data for this work can be found in e-version of this paper online.

## CRediT authorship contribution statement

Wenbin Liao: Conceptualization, Methodology, Software, Validation, Formal analysis, Investigation, Data curation, Visualization, Writing – original draft, Writing – review & editing. Le Wang: Investigation, Writing – review & editing. Xuefeng Yan: Writing – review & editing, Supervision, Funding acquisition.

## Declaration of generative AI and AI-assisted technologies in the manuscript preparation process

During the preparation of this work the authors used Codex (OpenAI) to improve the clarity and readability of the manuscript and assist with debugging Python scripts. After using this tool, the authors reviewed and edited the content as needed and take full responsibility for the content of the published article.

