## Supplementary Material for DuoSparse for "DuoSparse: Dual-agent-guided Sparse Multi-objective Optimization for Microbial Cell Factory Design"

### S1. Gene-priority rubric and generation settings

Both stages used temperature 0 and a maximum of 8,192 output tokens per call, with limits of 20 and 12 agent steps per gene for the Analyst and Reviewer, respectively. The agents used smolagents.ToolCallingAgent. PubMed searches began with the gene name or a verified alias and the host species, with query refinement as needed; retrieved titles and available abstracts supplied the literature evidence. For *Y. lipolytica*, the Reviewer also received available UniProt identity summaries and could retrieve the full annotations.

Table S1 defines the shared importance rubric. Confidence was high for convergent, specific evidence requiring little inference; medium for consistent evidence involving an explicit inferential step; and low for sparse, conflicting, extrapolated or largely hypothetical evidence. Confidence described evidential support, not a calibrated probability. Missing publications, essentiality or zero reference flux alone did not justify levels 4–5.

### S2. Model conditions, search settings and numerical validation

Table S2 gives the task conditions. Candidate selection did not depend on predicted product improvement or reference enzyme activity. In *Y. lipolytica*, the generic pseudoenzyme was excluded from editing, while its reactions and protein demand remained in the model.

For an active coordinate in the sparse representation, $0\leq d_{i}<0.2$, $0.2\leq d_{i}<0.5$ and $0.5\leq d_{i}\leq1$ encoded KO, KD and OE, respectively. Within the latter two intervals, linear rescaling gave strengths in $[0.4,1)$ and $(1,10]$, with endpoint handling preserving the assigned intervention type. A zero mask entry left the gene unedited. NSGA-II was implemented using pymoo (Blank and Deb, 2020); comparison-specific search parameters are given in Table S3.

Duplicates were identified from exact decoded edit schemes without rounding intervention strengths. Initial candidates were compared within the batch; offspring were screened against the current parents and previously retained offspring in the batch. The same sampling or variation operators generated replacements for duplicates, subject to the remaining evaluation budget. Prescoring candidates contributed to numerical priorities but were not inserted into the initial population.

Numerical prescoring comprised five rounds, each sampling one intervention per gene and ranking the resulting D objective vectors by nondominated front number. Lower rank sums indicated higher priority. Both sparse backbones reused the same numerical scores across runs, with the full 5D cost charged to each run. Agent ratings were likewise fixed across runs. Each shuffled-control run used one joint permutation of Reviewer importance and confidence ratings, held fixed throughout that run.

Both tasks used Gurobi automatic method selection with presolve disabled and FeasibilityTol = 10⁻⁹; solution acceptance followed Section 2.2 of the main text. Penalty points were excluded from saved final fronts. Offline re-evaluation restored each saved edit scheme without rounding KD or OE strengths and required

$\left| f_{j}^{\mathrm{check}}-f_{j}^{\mathrm{search}} \right|\leq{10}^{-8}+{10}^{-6}\left| f_{j}^{\mathrm{search}} \right|,\quad j=1,2,3.$	(S1)

All 18,000 *S. cerevisiae* and 8,000 *Y. lipolytica* final candidates reproduced their stored objectives within these tolerances and remained nondominated within their respective runs.

### S3. Additional performance measures and design-selection criteria

#### Additional indicators

Endpoint indicators used complete re-evaluated fronts before display filtering or reference insertion. For *S. cerevisiae*, the first saved identifier was retained for each distinct edit scheme; for *Y. lipolytica*, all designs retained after re-evaluation and reranking were used. Distinct designs with identical objectives contributed separately to design-level summaries. The empirical reference fronts contained 1,968 and 1,844 distinct nondominated objective vectors for *S. cerevisiae* and *Y. lipolytica*, respectively.

HV and distance indicators were computed with pymoo (Blank and Deb, 2020). Using the normalized run vectors $\mathcal{A}_{r}$ and empirical reference front $\mathcal{R}$ defined in Section 2.6, conventional inverted generational distance was

$\mathrm{IGD}(\mathcal{A}_{r},\mathcal{R})=\frac{1}{\left| \mathcal{R} \right|}\sum_{\boldsymbol{z}\in\mathcal{R}} \min_{\boldsymbol{a}\in\mathcal{A}_{r}}\left\| \boldsymbol{a}-\boldsymbol{z} \right\|_{2}.$	(S2)

Both IGD and IGD⁺ used arithmetic mean distances; lower values were preferred.

CSD followed Su et al. (2022), using actual edit counts to measure sparsity. Each run supplied an indexed collection of designs $\mathcal{P}_{r}$. Using original objective vectors, run r outranked run s in convergence if more than half of the vectors in s were dominated by at least one vector in r, and more than half of the vectors in r dominated at least one vector in s. Dominance required no worse values in all objectives and a strictly better value in at least one, using exact comparisons. Repeatedly removing collections with no superior predecessor gave convergence levels $c_{r}=1,2,\ldots$. The same procedure gave sparsity levels $s_{r}$, with r outranking s when its mean edit count was at least one lower: $\overline{k}_{r}+1\leq\overline{k}_{s}$.

For the distribution component, 200 common reference directions were generated using pymoo's Riesz-energy method (seed 1) and scaled to intersect $\sum_{j}y_{j}=1$. Each normalized objective vector was projected orthogonally onto that plane. Each direction–plane intersection was assigned to its nearest projected design in Euclidean distance, with ties resolved by stored design order. The population standard deviation of the assignment counts across all designs, including zeros, gave $d_{r}$. The harmonic combination $h_{r}=2c_{r}s_{r}/(c_{r}+s_{r})$ determined ascending groups of distinct values, indexed by $g_{r}$. The final score was

$\mathrm{CSD}_{r}=d_{r}+\sum_{\mathcal{l<}g_{r}} \max_{t:g_{t}\mathcal{=l}}d_{t}.$	(S3)

Lower CSD was preferred. Its levels and offsets depend on the compared collections; calculations therefore used the 90-run and 40-run task cohorts separately.

#### Engineering summaries and visualization

For *S. cerevisiae*, high-production discovery counted runs containing at least one design with secretion >3 mmol gDW⁻¹ h⁻¹, either without an edit limit or with 1–10 edits. Maximum secretion at or above reference growth used a tolerance of 10⁻⁹ h⁻¹. For *Y. lipolytica*, each run contributed its maximum citrate secretion after filtering by an edit limit of 5, 10, 15 or 20, or separately by a minimum growth rate from 0.1 to 0.5 h⁻¹ in steps of 0.1 h⁻¹. All subsets were nonempty. The original growth-floor comparison used the full-front maximum to preserve the feasibility tolerance; edit-limited subsets included the unedited design when present. Attainment counts required the same design to satisfy both the edit limit and the secretion threshold.

Generation-level HV and IGD⁺ used saved search objectives and the task-specific scale and empirical reference front from the final candidates. At each FE checkpoint, the last saved front not exceeding that budget was used; no values were imputed before the first saved front. Figure 2 trajectories show medians across runs, with interquartile bands in Fig. 2b and interquartile error bars at 30,000, 40,000 and 50,000 FE in Fig. 2c. The error bars are slightly offset horizontally for visibility. Figure 4c uses the first saved search front reaching citrate secretion ≥4 mmol gDW⁻¹ h⁻¹. Its cumulative proportion retains all ten runs in the denominator, including unreached runs, and total FE includes numerical prescoring. These search-history events are distinct from attainment on re-evaluated final fronts. Only final fronts underwent offline re-evaluation.

For Fig. 3b, an edited gene contributed one occurrence per retained design. High-priority fractions were calculated within each run and then averaged with equal weights. Original Reviewer ratings provided a common classification across configurations; Analyst or permuted Reviewer ratings provided the alternative classification for their respective controls.

For Fig. 2d, the fifth of ten runs ordered by mean edit count was selected, followed by the 100th of 200 designs ordered by edit count within that run. Ties were resolved by run or solution identifier. These lower-middle ranks selected actual runs and designs. The shared gene order followed Reviewer importance, then confidence, with model order resolving remaining ties; this ordering affected display only.

#### Statistical comparisons

Two-sided Mann–Whitney U tests used the normal approximation with tie and continuity corrections and ten independent runs per configuration. Main-task comparisons against DuoSparse covered the six metrics in Table 1 and maximum secretion. Additional within-SparseEA comparisons evaluated numerical, Analyst and shuffled Reviewer priors against SparseEA-Dual on HV, IGD⁺, mean edit count, maximum secretion and maximum molar yield. For *Y. lipolytica*, comparisons covered all seven endpoints in Table 2. Its attainment endpoint assigned each run 1 if its re-evaluated final front contained a design with citrate secretion ≥4 mmol gDW⁻¹ h⁻¹ at any edit count, and 0 otherwise. Other engineering summaries are descriptive.

### S4. Supporting results for the *Saccharomyces cerevisiae* task

Tables S4–S6 provide pairwise performance comparisons, source-linked examples of evidence reassessment, and predicted production and high-production discovery, respectively.

#### Selected designs

Among the 2,000 retained DuoSparse designs, $S_{M}$ was selected retrospectively for biological interpretation; $S_{P}$ and $S_{Y}$ maximized predicted secretion and molar yield, respectively. The SparseEA2-Single comparator $S_{C}$ was the design with the fewest edits among those with secretion >3 mmol gDW⁻¹ h⁻¹, with ties resolved by higher secretion and then run and solution identifiers. $S_{R}$ denotes the common reference. The same design labels are used in Fig. 3. Table S7 lists their interventions, Reviewer priorities and membership in the original 52-gene candidate list. Saved design records retain the original identifiers, full-precision phenotypes and interventions.

### S5. Supporting results for the *Yarrowia lipolytica* task

Tables S8 and S9 provide additional endpoint results and pairwise comparisons against DuoSparse, respectively.

#### Selected production and growth-oriented designs

Among the 2,000 retained DuoSparse designs, P attained the highest predicted citrate secretion. G attained the highest secretion among designs with growth ≥0.3 h⁻¹; ties were resolved by fewer edits and then ascending run and solution identifiers. R denotes the fixed reference. Saved design records retain the original identifiers and full-precision phenotypes. Table S10 gives all interventions in P and G. Run-level first-attainment times and growth-requirement summaries underlying Fig. 4c and 4e are retained with the figure source data.

### Supplementary tables

#### Table S1. Five-level importance rubric shared by the Analyst and Reviewer.

| **Level** | **Interpretation** | **Evidence basis** |
| --- | --- | --- |
| 1 | Strong target-specific relevance | A modeled product-pathway role with a concrete engineering rationale, or supported engineering evidence for the same host and product. |
| 2 | Specific mechanistic relevance | A model-supported precursor, cofactor, competing-pathway, growth, substrate-use or enzyme-resource mechanism, with an inferential gap to engineering benefit. |
| 3 | Plausible or unresolved relevance | Nonspecific mechanistic links, conflicting findings or insufficient information. Low confidence applies when knowledge is insufficient to judge relevance. |
| 4 | Weak relevance | Functional and model evidence supports a weak relationship to the three objectives. |
| 5 | Very low relevance | Evidence supports very low relevance under the supplied conditions. |

Levels are ordinal, with 1 indicating the highest priority. Evidence from combined interventions can support relevance without establishing an isolated single-gene effect. H, M and L denote high, medium and low confidence, respectively.

#### Table S2. Model conditions and phenotype constraints.

| **Setting** | ***S. cerevisiae*** | ***Y. lipolytica*** |
| --- | --- | --- |
| Model | ecYeastGEM batch, internal version 8.3.4 | Base eciYali5-GEM |
| Carbon source | Glucose | Glycerol |
| Target product | 2-Phenylethanol | Citrate |
| Candidate genes, D | 968 | 680 |
| Minimum product secretion | 0.01 | 0 |
| Minimum specific growth rate | 0.1 | 0.1 |
| Substrate uptake bounds | 0.01–1000 | 0–10 |
| Oxygen uptake bounds | 0–1000 | 0–20 |
| Reference $(q_{P},\mu,q_{S})$ | (2, 0.223593, 16.245437) | (0, 0.660557, 10) |
| Product, biomass and substrate reactions | r_1589, r_2111, r_1714_REV | 1687, xBIOMASS, 1808 |
| Oxygen uptake reaction | r_1992_REV | 1992 |
| Protein-pool capacity | 0.103720024310123 g protein gDW⁻¹ | 49.49 mg protein gDW⁻¹ |
| Maintenance reaction | r_4046 fixed at 0.7 mmol gDW⁻¹ h⁻¹ | Original xMAINTENANCE lower bound of 0 retained |
| Other medium bounds | Original model bounds retained | Ammonium, phosphate, sulfate, water and H⁺ uptake allowed up to 1000 mmol gDW⁻¹ h⁻¹ each; other carbon sources closed |
| Rejected-evaluation objective vector | $[-{10}^{-9},-{10}^{-9},1000]$ | $[1000,1000,1000]$ |

Growth rates are in h⁻¹ and secretion and uptake rates in mmol gDW⁻¹ h⁻¹. Uptake is a nonnegative magnitude. Protein-pool capacities were fixed across interventions, and evaluations used full-precision reference flux vectors. Positive infinite upper bounds in the *S. cerevisiae* model were replaced by 1000. The *Y. lipolytica* conditions did not impose nitrogen limitation or represent pH explicitly.

#### Table S3. Search parameters for the three algorithm backbones.

| **Parameter** | **NSGA-II** | **SparseEA** | **SparseEA2** |
| --- | --- | --- | --- |
| Initial activation | Independent probability 6/D per gene | Prior-guided tournaments (Section 2.4) | Prior-guided tournaments (Section 2.4) |
| Initial intervention sampling | KO/KD/OE probabilities: 0.2/0.3/0.5 | Independent uniform Dec on [0,1] | Independent uniform Dec on [0,1] |
| SBX pair probability | 0.9 | 1 | 1 |
| SBX distribution index | 15 | 20 | 20 |
| SBX coordinate handling | Crossover probability 0.5 | Coefficient set to 1 with probability 0.5 | Coefficient set to 1 with probability 0.5 |
| Polynomial mutation scope | Individual probability 1; coordinate probability 0.05 | Coordinate probability 1/D | One of four ordered groups, sampled uniformly |
| Polynomial mutation distribution index | 20 | 20 | 20 |
| Polynomial mutation random variate | Independent across coordinates | Independent across coordinates | Shared within the selected group |
| Mask-mutation scope | Not applicable | All genes | Selected Dec group |
| Mask addition/deletion probability | Not applicable | 0.5/0.5 for each mask operator | 0.5/0.5 for each mask operator |
| Additional uniform gene-selection branch | Not applicable | Disabled | Disabled |

D is the number of editable genes. SparseEA2 settings also apply to DuoSparse and its single-agent and shuffled-prior controls. The SBX coordinate probability in NSGA-II and coefficient setting in the sparse operators are distinct mechanisms. Population sizes, initialization limits and total evaluation budgets are specified in Sections 2.4–2.5 of the main text.

#### Table S4. Pairwise performance comparisons for the *S. cerevisiae* task.

| **Reference configuration** | **Comparator** | **HV** | **IGD⁺** | **IGD** | **CSD** | **Mean edits** | **Maximum secretion** | **Maximum molar yield** |
| --- | --- | --- | --- | --- | --- | --- | --- | --- |
| DuoSparse | NSGA-II | **0.001008** | **0.003611** | **0.005795** | **0.001706** | **1.827e-04** | **0.01133** | **0.02113** |
| DuoSparse | SparseEA | **1.827e-04** | **1.827e-04** | **1.827e-04** | **4.396e-04** | **1.827e-04** | **1.827e-04** | **1.827e-04** |
| DuoSparse | SparseEA2 | **1.827e-04** | **4.396e-04** | **3.298e-04** | **0.001008** | **1.817e-04** | **3.298e-04** | **0.001315** |
| DuoSparse | SparseEA-Single | **0.004586** | **0.007285** | **0.01726** | 0.1405 | **0.02113** | 0.05390 | 0.1620 |
| DuoSparse | SparseEA-Dual | **0.005795** | **0.01402** | **0.02113** | 0.1620 | **0.04515** | 0.05390 | **0.02113** |
| DuoSparse | SparseEA-Shuffled | **0.003611** | **0.01133** | **0.01133** | **0.007285** | **7.685e-04** | 0.08897 | **0.02113** |
| DuoSparse | SparseEA2-Single | 0.1620 | 0.2730 | 0.3447 | 1.000 | 0.6232 | 0.3075 | **0.02575** |
| DuoSparse | SparseEA2-Shuffled | **0.02575** | 0.08897 | **0.03121** | **0.009108** | **0.03764** | **0.01726** | 0.05390 |
| SparseEA-Dual | SparseEA | **1.827e-04** | **1.827e-04** | — | — | **1.827e-04** | **1.827e-04** | **5.828e-04** |
| SparseEA-Dual | SparseEA-Single | 0.3447 | 0.3075 | — | — | 0.7913 | 0.7337 | 1.000 |
| SparseEA-Dual | SparseEA-Shuffled | 0.1405 | 0.1405 | — | — | **0.03764** | 0.9698 | 0.5708 |

Values are two-sided Mann–Whitney U test p-values for ten independent runs per configuration. Bold indicates p < 0.05; a dash indicates that the comparison was not performed. Tables 1 and S6 give the corresponding descriptive statistics. Maximum secretion and maximum yield are separate run-level endpoints.

#### Table S5. Source-linked examples of evidence reassessment.

| **Gene (systematic ID)** | **Analyst → Reviewer** | **Primary source** | **Evidence reassessment** |
| --- | --- | --- | --- |
| *LEU2* (YCL018W) | 2/M → 1/M | Li et al. (2018); PMID 29305698 | The reported decreases of 13.21% in 2-phenylethanol and 33.74% in isoamyl alcohol concerned homozygous *LEU1* deletion, not *LEU2*. The authors described similar decreases for *LEU2* deletion, supporting its task relevance. |
| *ARO1* (YDR127W) | 1/H → 1/M | Reifenrath and Boles (2018); PMID 29330068 | The cited experiments targeted mandelic and 4-hydroxymandelic acids. The Reviewer retained high pathway relevance but lowered confidence in the target-product inference; an additional 2-phenylethanol-specific search returned no records. |
| *TAM41* (YGR046W) | 4/M → 4/H | Tamura et al. (2013); PMID 23623749 | Newly retrieved biochemical evidence supported mitochondrial CDP-diacylglycerol synthase activity. Confidence increased while task priority remained at level 4. |

Ratings use the rubric and confidence definitions in Section S1. Arrows compare saved ratings; the Reviewer assessed source-linked claims without seeing the Analyst's ratings or rationale. These cases illustrate source attribution, task relevance and evidence acquisition, respectively.

#### Table S6. Predicted production and high-production discovery in the *S. cerevisiae* task.

| **Configuration** | **Maximum 2-phenylethanol secretion** | **Runs with secretion >3** | **Runs with 1–10 edits and secretion >3** |
| --- | --- | --- | --- |
| NSGA-II | 3.039 (0.296) | 7/10 | 0/10 |
| SparseEA | 2.170 (0.106) | 0/10 | 0/10 |
| SparseEA2 | 2.403 (0.406) | 2/10 | 0/10 |
| SparseEA-Single | 2.911 (0.507) | 6/10 | 4/10 |
| SparseEA-Dual | 3.071 (0.296) | 6/10 | 5/10 |
| SparseEA-Shuffled | 2.948 (0.546) | 6/10 | 4/10 |
| SparseEA2-Single | 3.058 (0.502) | 6/10 | 5/10 |
| SparseEA2-Shuffled | 2.819 (0.535) | 4/10 | 4/10 |
| DuoSparse | 3.345 (0.179) | 10/10 | 8/10 |

Secretion is in mmol gDW⁻¹ h⁻¹. Maximum secretion is the mean (sample SD) of ten run-level maxima. Counts give runs containing at least one qualifying design on the re-evaluated final front; edit limits were applied after search. The maximum-secretion comparisons are reported in Table S4; discovery counts are descriptive.

#### Table S7. Complete interventions, Reviewer priorities and candidate-list membership of the designs in Fig. 3.

| **Case** | **Gene (systematic ID)** | **Edit and factor** | **Applied enzyme-use bound** | **Reviewer level** | **In original 52-gene list** |
| --- | --- | --- | --- | --- | --- |
| $S_{M}$ | *PGK1* (YCR012W) | KD 0.622 | UB 9.004e-06 | 2 | No |
| $S_{M}$ | *ENO1* (YGR254W) | OE 1.42 | LB 4.765e-05 | 2 | No |
| $S_{M}$ | *PGI1* (YBR196C) | KD 0.863 | UB 4.876e-06 | 2 | Yes |
| $S_{M}$ | *PDE1* (YGL248W) | OE 2.558† | LB 2.558e-08 | 4 | No |
| $S_{M}$ | *BNA2* (YJR078W) | KD 0.8354 | UB 2.625e-08 | 2 | No |
| $S_{M}$ | *ARO8* (YGL202W) | KO 0 | UB 0 | 1 | Yes |
| $S_{M}$ | *COX12* (YLR038C) | KD 0.8635 | UB 3.446e-06 | 2 | No |
| $S_{M}$ | *ARO10* (YDR380W) | OE 1.693 | LB 1.65e-06 | 1 | Yes |
| $S_{P}$ | *GPM1* (YKL152C) | KD 0.7109† | UB 7.109e-09 | 2 | No |
| $S_{P}$ | *PGI1* (YBR196C) | KD 0.6136 | UB 3.467e-06 | 2 | Yes |
| $S_{P}$ | *ARO3* (YDR035W) | KD 0.7004† | UB 7.004e-09 | 1 | Yes |
| $S_{P}$ | *ADH5* (YBR145W) | KD 0.858† | UB 8.58e-09 | 1 | Yes |
| $S_{P}$ | *YCF1* (YDR135C) | KD 0.6285† | UB 6.285e-09 | 4 | No |
| $S_{P}$ | *PYK2* (YOR347C) | KD 0.8872† | UB 8.872e-09 | 2 | Yes |
| $S_{P}$ | *NCE103* (YNL036W) | OE 5.721† | LB 5.721e-08 | 3 | No |
| $S_{P}$ | *ARO10* (YDR380W) | OE 1.771 | LB 1.727e-06 | 1 | Yes |
| $S_{P}$ | *TGL5* (YOR081C) | KO 0 | UB 0 | 4 | Yes |
| $S_{P}$ | *HSU1* (YLL058W) | KD 0.7358 | UB 5.404e-08 | 4 | No |
| $S_{Y}$ | *ADH2* (YMR303C) | KD 0.7301† | UB 7.301e-09 | 1 | No |
| $S_{Y}$ | *ADE3* (YGR204W) | OE 9.083 | LB 3.735e-07 | 3 | No |
| $S_{Y}$ | *ADH3* (YMR083W) | OE 7.975† | LB 7.975e-08 | 1 | No |
| $S_{Y}$ | *ATP1* (YBL099W) | OE 3.601 | LB 4.945e-07 | 2 | No |
| $S_{Y}$ | *PYC1* (YGL062W) | KD 0.4704 | UB 1.735e-06 | 2 | Yes |
| $S_{Y}$ | *PGI1* (YBR196C) | KD 0.4018 | UB 2.27e-06 | 2 | Yes |
| $S_{Y}$ | *ADH7* (YCR105W) | KD 0.5106† | UB 5.106e-09 | 1 | No |
| $S_{Y}$ | *IDH2* (YOR136W) | KD 0.6721† | UB 6.721e-09 | 2 | No |
| $S_{Y}$ | *YJU3* (YKL094W) | KO 0 | UB 0 | 4 | No |
| $S_{Y}$ | *PHA2* (YNL316C) | OE 1.413 | LB 4.139e-07 | 1 | Yes |
| $S_{Y}$ | *ACO2* (YJL200C) | OE 3.236† | LB 3.236e-08 | 2 | No |
| $S_{Y}$ | *RPE1* (YJL121C) | KO 0 | UB 0 | 2 | Yes |
| $S_{Y}$ | *ALD2* (YMR170C) | KD 0.7269† | UB 7.269e-09 | 1 | No |
| $S_{Y}$ | *LSC1* (YOR142W) | KD 0.6641† | UB 6.641e-09 | 3 | No |
| $S_{Y}$ | *TPS1* (YBR126C) | KD 0.5503 | UB 5.489e-08 | 2 | No |
| $S_{Y}$ | *EMI2* (YDR516C) | KD 0.5923 | UB 1.792e-06 | 2 | No |
| $S_{C}$ | *PGI1* (YBR196C) | KD 0.4341 | UB 2.452e-06 | 2 | Yes |
| $S_{C}$ | *PHA2* (YNL316C) | OE 1.676 | LB 4.909e-07 | 1 | Yes |

Bounds are in mmol enzyme gDW⁻¹. KO sets the upper bound (UB) to zero; KD sets the UB and OE the lower bound (LB). Factors multiply $\max(u_{\mathrm{ref}},{10}^{-8})$; † marks use of this numerical floor. Factors describe model enzyme-use constraints, not measured expression changes. Membership in the original ecFSEOF-derived 52-gene list depends on systematic gene identity, irrespective of the proposed edit direction. Values are rounded for presentation; the saved design records retain full precision.

#### Table S8. Additional endpoint indicators for glycerol-to-citrate strain design.

| **Configuration** | **IGD ↓** | **CSD ↓** | **Runs with secretion ≥4 ↑** |
| --- | --- | --- | --- |
| SparseEA | 0.045141 (0.006640) | 22.3115 (5.5809) | 4/10 |
| SparseEA2 | 0.040700 (0.008578) | 17.6637 (4.4389) | 7/10 |
| SparseEA-Dual | 0.036687 (0.006338) | 12.5713 (8.7302) | 6/10 |
| DuoSparse | 0.033418 (0.004998) | 9.3053 (8.7512) | **8/10** |

IGD and CSD are mean (sample SD) across ten runs. Counts give runs retaining at least one design with citrate secretion ≥4 mmol gDW⁻¹ h⁻¹ at any edit count (n/10). CSD is relative to the 40-run cohort.

#### Table S9. Pairwise comparisons against DuoSparse for the *Y. lipolytica* task.

| **Comparator** | **HV** | **IGD⁺** | **Mean edits** | **Maximum citrate secretion** | **Maximum molar yield** | **Maximum secretion with ≤10 edits** | **Runs with secretion ≥4** |
| --- | --- | --- | --- | --- | --- | --- | --- |
| SparseEA | **0.002202** | **0.002202** | **0.000183** | **0.037635** | 0.053903 | **0.017257** | 0.082736 |
| SparseEA2 | **0.011330** | **0.017257** | **0.000440** | 0.185877 | 0.344704 | **0.004586** | 0.650556 |
| SparseEA-Dual | 0.384673 | 0.427355 | **0.037635** | 0.344704 | 0.241322 | 0.212294 | 0.366191 |

Values are two-sided Mann–Whitney U test p-values for ten independent runs per configuration. Bold indicates p < 0.05. Tables 2 and S8 give the corresponding descriptive statistics. The attainment endpoint uses binary run-level outcomes, as defined in Section S3. U statistics and the corresponding run-level inputs are retained in the statistical analysis records.

#### Table S10. Complete enzyme-use interventions in the production- and growth-oriented designs.

| **Case** | **Model gene ID** | **Edit and factor** | **Applied bound (mg enzyme gDW⁻¹)** |
| --- | --- | --- | --- |
| P | YALI0B02178g | KD 0.743811† | UB 7.43811e-09 |
| P | YALI0B02948g | OE 8.74950† | LB 8.74950e-08 |
| P | YALI0C06369g | OE 4.45766 | LB 1.84094 |
| P | YALI0E02684g | OE 3.97585† | LB 3.97585e-08 |
| P | YALI0E10307g | OE 3.29016 | LB 0.173807 |
| G | YALI0B07667g | OE 3.28074 | LB 0.0384388 |
| G | YALI0B08536g | KD 0.983638† | UB 9.83638e-09 |
| G | YALI0B22924g | KO 0 | UB 0 |
| G | YALI0C09636g | KD 0.834318† | UB 8.34318e-09 |
| G | YALI0C13508g | KO 0 | UB 0 |
| G | YALI0D04741g | KD 0.893866 | UB 0.0143175 |
| G | YALI0D09361g | KD 0.483049† | UB 4.83049e-09 |
| G | YALI0D16357g | KO 0 | UB 0 |
| G | YALI0D27016g | KO 0 | UB 0 |
| G | YALI0E00638g | OE 2.49461 | LB 0.509146 |
| G | YALI0E14949g | KD 0.440174 | UB 0.383359 |
| G | YALI0E18238g | OE 4.36783† | LB 4.36783e-08 |
| G | YALI0E21021g | KO 0 | UB 0 |
| G | YALI0E22649g | KD 0.473466 | UB 0.264707 |
| G | YALI0E31086g | KD 0.486198 | UB 0.00755045 |
| G | YALI0F05214g | OE 3.73299 | LB 0.412214 |
| G | YALI0F09273g | KO 0 | UB 0 |
| G | YALI0F16819g | OE 1.60629 | LB 4.27604 |

Bounds apply to positive enzyme use, $u=-v_{\mathrm{usage}}$. KO fixes u = 0; KD sets an upper bound (UB) and OE a lower bound (LB). Factors multiply $\max(u_{\mathrm{ref}},{10}^{-8})$ in mg enzyme gDW⁻¹; † marks use of this numerical floor. All seven marked interventions had zero reference use. Factors specify model constraints, not measured expression changes. Values are rounded for presentation; the saved design records retain full precision.
